# Asking the Cell-Response Language Model CellGemma: Prompt Coverage, Specificity and Inference Cost

**DOI:** 10.64898/2026.12.11.773294

**Authors:** Zhaojie Chai, George Em Karniadakis

## Abstract

A single-gene disease is the simplest question one can put to a model that predicts how a cell responds to a perturbation: one gene is lost. CellGemma is a language model that answers such questions as text. Its prompt shows the cell as the names of its 1000 most expressed genes. We ask what the model can do when the disease gene is not among them. We take the 135 diagnostic-grade genes of three public clinical panels, for rare anaemias, haemoglobinopathies and lysosomal storage disorders. Every one of them can be asked about. In seven baseline profiles 84 of the 135 are never among the genes the prompt shows. We then asked 53 knockdowns on the K562 cell line, 23 of a gene that the prompt shows and 30 of a gene that it does not. A knockdown lowers its own gene. The model lists the knocked-down gene as lowered in most complete draws for 17 of the 23 shown genes and for 3 of the 30 others. For 21 of the knockdowns we also edited the name of the gene in the prompt’s gene lists. With the name taken out the seven shown genes among them are still listed down in 38 of 55 complete draws against 42 of 59 before. Putting the name in for the other fourteen moves 16 of 123 to 23 of 111. What separates the two groups is how highly the cell expresses the gene, not whether its name stands in the prompt. *GBA1*, the gene of Gaucher disease, is not on the K562 gene list at all, and no answer can name it. For genes with a direction measured in Gaucher patients, the answers to the *GBA1* knockdown match the measurement for 11 of 15 listed genes. The answers to seven other knockdowns match it for 56 of 78. On macrophages of the healthy liver, the cell in which the storage diseases act, 18 of 112 draws ended; on that profile the model runs to the token limit. The answers have a price. Time is linear in the tokens decoded, 44.95 ms per step on one H100, so one usable answer costs 106.6 s on the K562 profile and 410.5 s on the liver macrophage one. Every draw, the scorer and the timings are public.

## 1 Introduction

Models that predict the transcriptional response of a cell to a perturbation are now offered as a substitute for some experiments [1–3]. CellGemma is one of them [4]. It is a language model. The cell is given to it as text and it writes its answer as text. A single-gene disease is the cleanest question such a model can be asked. One gene is lost. The clinical picture says which cell suffers. For a number of these diseases the changed genes have been measured in patient cells.

This model stands at the end of a line of work. Pooled perturbation screens joined CRISPR perturbation to a single-cell readout [5, 6] and now reach genome scale [7]. Related screens cover pairs of perturbations [8], chemical perturbations in single cells [9] and bulk signatures of thousands of compounds [10]. The results have been gathered into one format [11] and into atlases of a hundred million cells [12]. Models followed the data. Autoencoders carry a response from one condition to another [13, 14] and graph models predict combinations that were never measured [15]. A second line pretrains a transformer on millions of cells and fine-tunes it on perturbation [16–18]. CellGemma belongs to a third line. It writes the cell as text and lets a language model answer in text [19, 20]. The text interface is what makes the prompt itself a variable.

Our interest is practical. In our multiscale framework for the clearance of red blood cells in sickle cell disease and Gaucher disease [21], the state of the macrophage is an input that we set from the literature. So is the lysosomal load of the macrophage in Gaucher disease [22]. The mechanical half of that framework is a family of particle models of the red cell and of its passage through the spleen, built for reticulocytes [23], stomatocytes [24], echinocytes [25], pocked cells [26], sickled cells [27] and the red cells of Gaucher disease [28]. They belong to the particle methods now used widely for blood cells [22, 29], soft matter [30] and collective motion [31, 32]. A model that predicts what a macrophage or a red cell precursor does when one gene is lost would supply the other half. The supply has to be read with care. Receptor abundance alone underpredicts the adhesion of Gaucher red cells, where the arrangement of the receptors carries part of the effect [33], much as the periodic skeleton of the axon concentrates sodium channels without changing the action potential [34].

In a first study we examined how the answers of CellGemma must be read [35]. One answer is one random draw. Many draws never end and cannot be decoded. And the prompt shows the model only the 1000 most expressed genes of the cell. An independent analysis of the model has since adopted these reading rules [36]. The last point is the subject here. A model can be asked to knock down any gene that has a sentence in the knowledge graph shipped with it. Whether the model sees that gene in the cell is a separate matter, and for disease genes it is the common case that it does not. Disease genes are often expressed at a low level in the cell where they act. We therefore ask two questions. How many clinically relevant genes fall outside the prompt? And does the answer to a knockdown depend on whether the model was shown the gene?

Both properties follow from how such a model writes. The answer comes one token at a time from a transformer [37] of the Gemma family [38]. The tokens are sampled. Two answers to one prompt therefore differ, and sampling at a temperature above zero is what keeps a long list of genes from collapsing into repetition [39]. One draw is a sample and not a prediction. We read sixteen draws of every question and keep what most of them agree on. Agreement across draws is the standard way to make a sampled answer stable [40].

Benchmarks of perturbation models have compared them with simple baselines [41–43]. The metric decides much of the verdict [44], and a split that respects the biology changes it again [45]. The foundation models raise the same question. Their zero-shot embeddings do not always beat a simple baseline [46], and the gene names alone carry part of what they learn [47]. Each of these comparisons needs a measured response. Reporting standards for machine learning in biology [48] and for language models in medicine [49] ask in addition what the model was shown. The test here needs no measured response. A knockdown lowers the knocked-down gene. A model that names genes that go down can be checked against that one fact for every gene it is asked about. What the model was shown is the prompt, and we set the prompt.

A question also has a price. Benchmarks in machine learning report the cost of an answer beside its quality [50], and for a model that writes, the cost is decoding one token at a time [51]. The energy of a single generative query is now measured in its own right [52]. A model that answers a knockdown with a ranked list of genes inherits this arithmetic. The length of the answer is the price, and a draw that never ends is decoded in full and then thrown away. We timed every run of this paper and report what a usable answer costs.

## 2 Methods

### Model and prompt

All runs use the released weights (google/cellgemma-e4b) with the code of the model card on one NVIDIA H100 GPU. A prompt has a fixed instruction, the perturbation in words, the baseline cell as the symbols of its 1000 most expressed genes in descending order, and the same list for the average prediction of the data set. A gene knockdown is given by the sentences about that gene in the knowledge graph distributed with the model. The model writes a list of genes marked up or down. Settings are those of the first study [35]: a temperature of 0.7, sixteen draws per question unless stated, and an answer may run to the end of the 16,384-token context.

### Reading an answer

We keep the rules of the first study. Only a draw that the model ended itself is counted, and we call it complete. A gene is reported by what the complete draws list: up in *k* of *n* and down in *m* of *n*. The two counts are never added. We do not use the decoded numbers here.

### Disease genes

We took the genes with the green rating, which marks a gene as diagnostic grade, in three panels of Genomics England PanelApp [53], downloaded on 8 December 2026: Rare anaemia (version 4.10, 80 of 104 genes green), Sickle cell, thalassaemia and other haemoglobinopathies (version 2.12, 5 of 5) and Lysosomal storage disorder (version 3.11, 55 of 56). The five genes of the second panel are all in the first. This gives 80 red cell genes and 55 lysosomal genes. Three symbols in the panels are older than the gene lists of the model. *GBA* was read as *GBA1*, *C15orf41* as *CDIN1* and *GIF* as *CBLIF*.

### Baselines

A baseline is the expression profile of the unperturbed cell. The model ships with control cells for two cancer lines, the erythroleukaemia line K562 (18,238 genes) and the lung carcinoma line A549. For K562 we use the pseudobulk of the 100 shipped control cells. For A549 we use its 100 shipped control cells the same way. Fig. 3 marks that profile *Tahoe (shipped)* after the atlas the cells come from [12]. Two monocyte profiles are those of the first study [35]. Three macrophage profiles are new. From public single-cell data of healthy tissue from deceased organ donors we summed the raw counts of 2103 liver macrophages and 2378 Kupffer cells [54] and of 1035 spleen macrophages [55], and scaled each profile as the Parse decoder of the model expects. The two cancer lines and the five immune profiles are the seven baselines. A gene is *shown* in a baseline if it is among the 1000 genes of the prompt. Genes are ranked by their counts in the baseline, and genes with equal counts keep the order of the model’s gene list.

### Knockdowns

All scored knockdowns are on the K562 pseudobulk. Eight are those of the first study (*MYC*, *CD47*, *GATA1*, *KLF1*, *ZBTB7A*, *SIRPA*, *BCL11A*, *GBA1* ). Fourteen followed. Six are red cell panel genes that the prompt shows (*RPS19*, *HBG2*, *TPI1*, *HSPA9*, *EPB41*, *HK1* ). Eight are genes it does not show: five red cell panel genes (*PIEZO1*, *ANK1*, *KCNN4*, *HBB*, *SLC4A1* ) and three genes of macrophage disorders (*CYBB*, *LIPA*, *SLC40A1* ). A third set of 32 follows a rule written down before the runs. It holds every red cell panel gene that the prompt shows and that the first two sets leave out, which is 16 genes (*RPL15*, *RPL11*, *RPS7*, *RPL5*, *RPS24*, *RPL9*, *RPL17*, *RPL35A*, *RPS29*, *RPL27*, *RPS26*, *RPS10*, *HBG1*, *RPL31*, *GLRX5*, *SBDS* ), and 16 of the 49 red cell panel genes that the K562 gene list holds, that the prompt does not show and that the first two sets leave out, drawn with a fixed seed (*ABCG5*, *CUBN*, *DHFR*, *EPB42*, *GCLC*, *GPI*, *HBA1*, *HBD*, *LARS2*, *SEC23B*, *SLC19A2*, *SLC25A38*, *SPTA1*, *SPTB*, *TF*, *UMPS* ). The two halves were queued alternately. The *GBA1* knockdown was repeated with 32 draws. Seven knockdowns were also asked on the liver macrophage profile.

### The name test

The first two sets hold 22 knockdowns. Twenty-one of them were asked a second time with one edit to the prompt; *GBA1*, which the K562 gene list does not hold, was left out. For a gene among the 1000 the prompt shows, the name was taken out and the next gene moved up, so the prompt still holds 1000 names. For a gene outside them, the name was put in at place 1000 in place of the gene that stood there. The same edit was made to the Source line and to the Mean Global prediction line. The expression values were not changed and the question still named the gene.

### Read-outs fixed in advance

Three read-outs were written down before the new runs: the number of complete draws, whether the knocked-down gene is listed down in its own knockdown, and the overlap of the answers between different knockdowns on the same baseline. The third is read both ways in Section 3.5: between two draws of one knockdown and between answers to different knockdowns. The statement under test was that the answer does not depend on whether the prompt shows the gene. It stands if the shown and the not-shown genes do not separate on these read-outs and fails if they do.

### Statistics

A knockdown is the unit of analysis, because the draws of one knockdown are not independent. Groups of knockdowns are compared with the two-sided Mann–Whitney test and counts of draws with Fisher’s exact test. One further comparison, of a gene under its own knockdown against the same gene under the other knockdowns, was made after the answers were read.

## 3 Results

### 3.1 Most diagnostic genes are not among the genes the prompt shows

All 135 panel genes have a sentence in the knowledge graph, so all of them can be asked about. Few of them are shown (Figs. 1 and 2). In the K562 baseline the prompt shows 22 of the 80 red cell genes. Eight of the others have no counts in the 100 control cells and two (*PKLR* and *RPS17* ) are not on the K562 gene list at all. None of the 55 lysosomal genes is shown in K562, and four of them, *GBA1* among them, are not on its gene list. How deep the prompt would have to reach to show them is in Fig. 3. At the 1000-gene cut no single baseline shows more than 24 of the 80 red cell genes or 12 of the 55 lysosomal ones, and the seven baselines together show 34 and 17 of them. Moving to the cell where a disease acts helps little. In macrophages of the healthy liver the prompt shows 12 of the 55 lysosomal genes. *GBA1*, the gene of Gaucher disease, is at rank 2,690 of 18,330 genes there. Over all seven baselines 46 of the 80 red cell genes and 38 of the 55 lysosomal genes are never shown, 84 of 135 in all.

**Figure 1:**
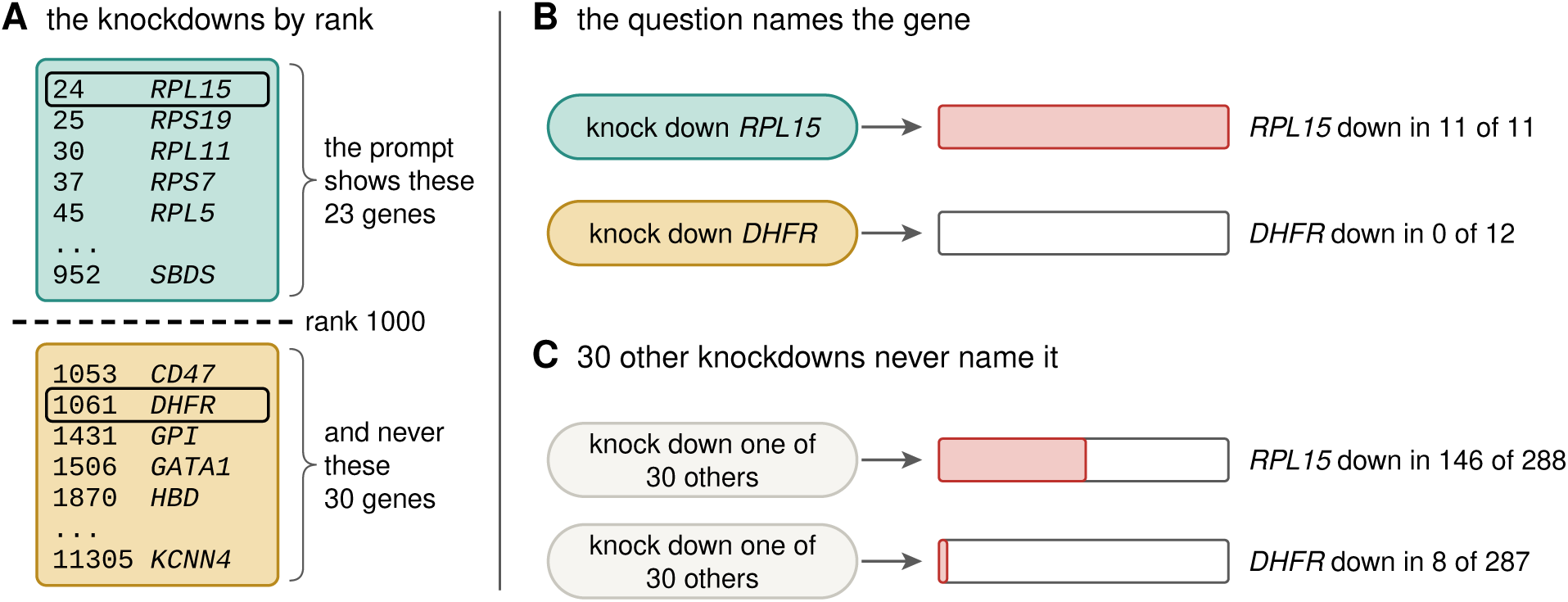
How highly the cell expresses a gene decides whether the answer lowers it. **A**: 53 of the 54 knockdowns of this work by their rank in the K562 pseudobulk profile; *GBA1* is not on the gene list of that cell and has no rank. The prompt shows the first 1000 genes, which hold twenty-three of them; the other thirty are below the cut. Each column lists its first five genes and its last one. Five genes have no counts in the profile, so they hold no real rank and are not among the rows; the brace still counts them among the thirty. **B**: the two knockdowns marked in A, one from each group. The bar is the share of the complete draws of that knockdown that list the knocked-down gene down. **C**: the same two genes under the other knockdowns that record them, whose questions never name them. *RPL15*, a gene the prompt shows, is listed down in more than half of those answers as well (146 of 288).

**Figure 2:**
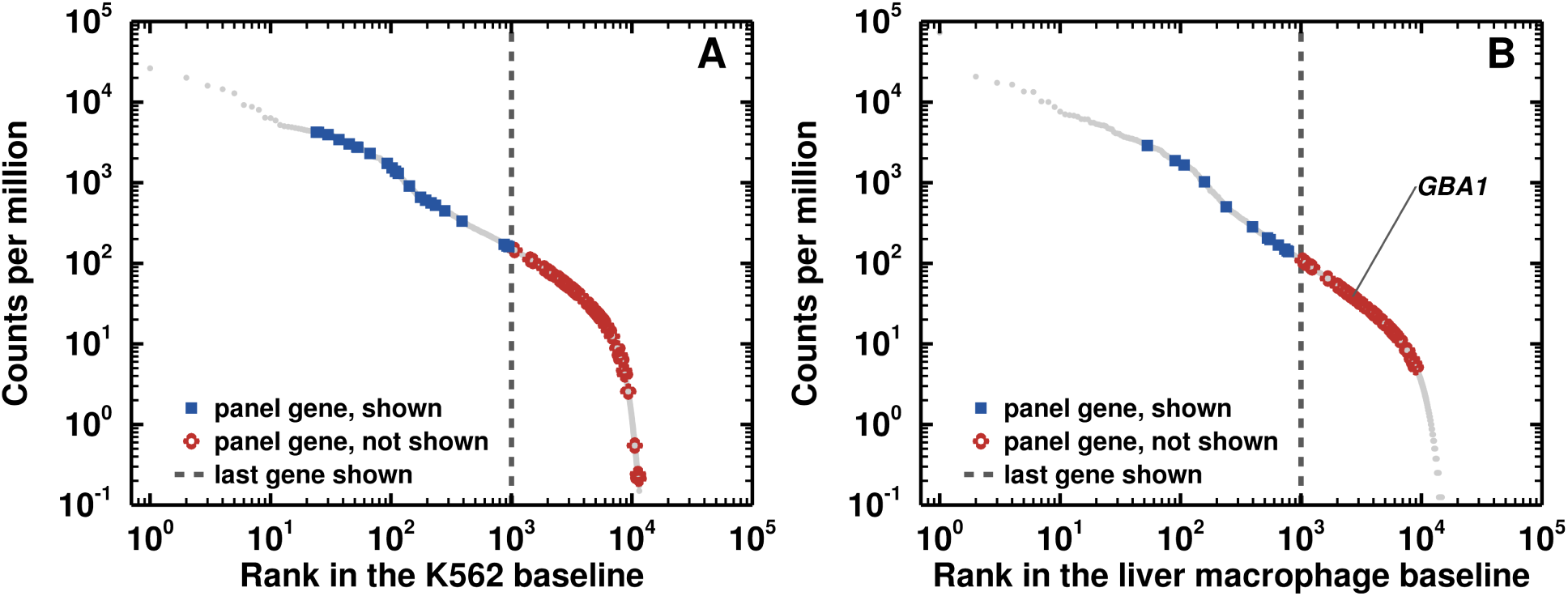
Diagnostic genes and the genes the prompt shows. Every gene of a baseline is drawn as counts per million against its rank (grey). The prompt shows the first 1000 genes (dashed line). **A**: the K562 baseline with the 80 red cell genes of the PanelApp panels. Twenty-two are shown (filled squares) and 48 are expressed but not shown (open circles). Ten cannot be drawn: eight have no counts and two are not on the gene list. **B**: macrophages of the healthy liver with the 55 genes of the lysosomal storage disorder panel. Twelve are shown and 43 are not, *GBA1* among them.

**Figure 3:**
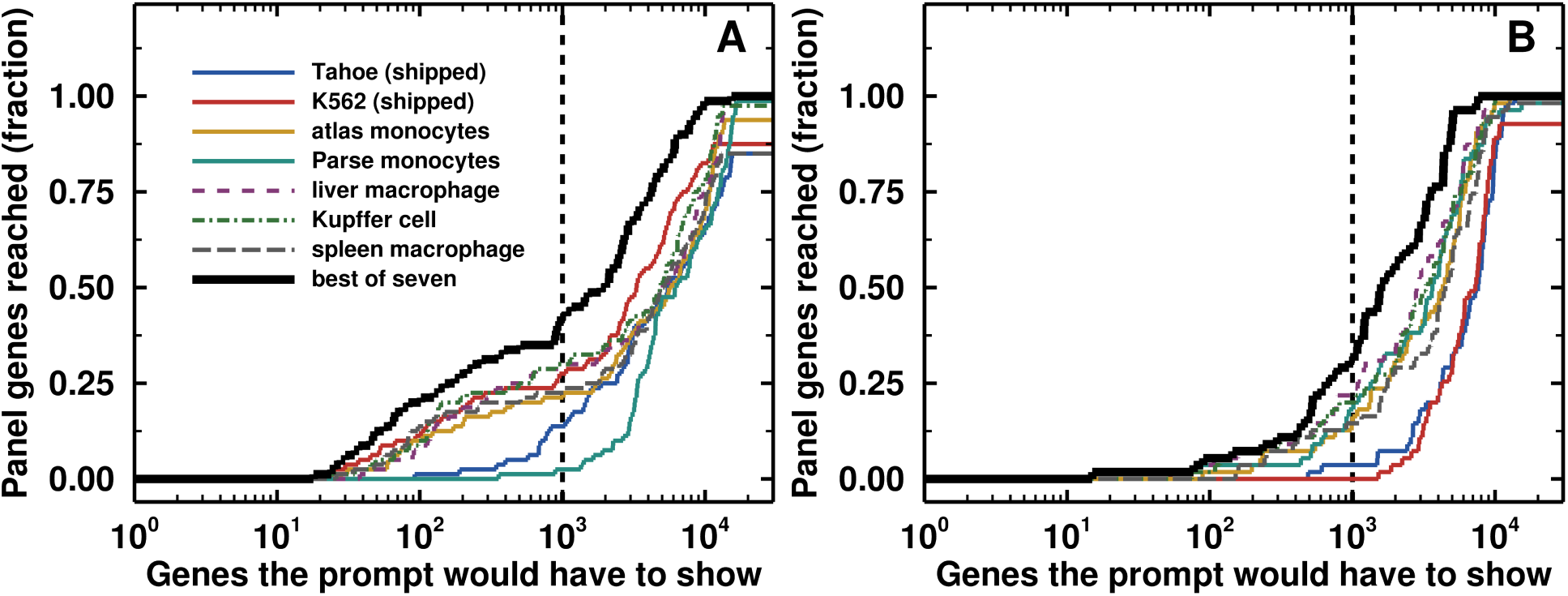
How far down the gene list a panel gene sits. For each baseline, the share of the panel genes whose rank is at most the value on the axis. The seven carry the names of the legend: Tahoe (shipped), K562 (shipped), the two monocyte profiles of the first study (atlas monocytes and Parse monocytes) and the three macrophage profiles (liver macrophage, Kupffer cell and spleen macrophage). The dashed line is the 1000 genes the prompt shows. The black curve takes each gene at its best rank over the seven baselines. **A**: the 80 red cell genes. **B**: the 55 lysosomal genes. A gene with no counts in a baseline, or one that is not on its gene list, reaches no rank there.

### 3.2 The knocked-down gene is lowered more often when the prompt shows it

Table 1 lists the 54 knockdowns on the K562 pseudobulk and Fig. 4 draws them against the rank of the gene. *GBA1* is not on the K562 gene list, so no answer can list it, and it is left out of the counts of this section. The prompt shows the gene in 23 knockdowns and does not show it in 30.

**Figure 4:**
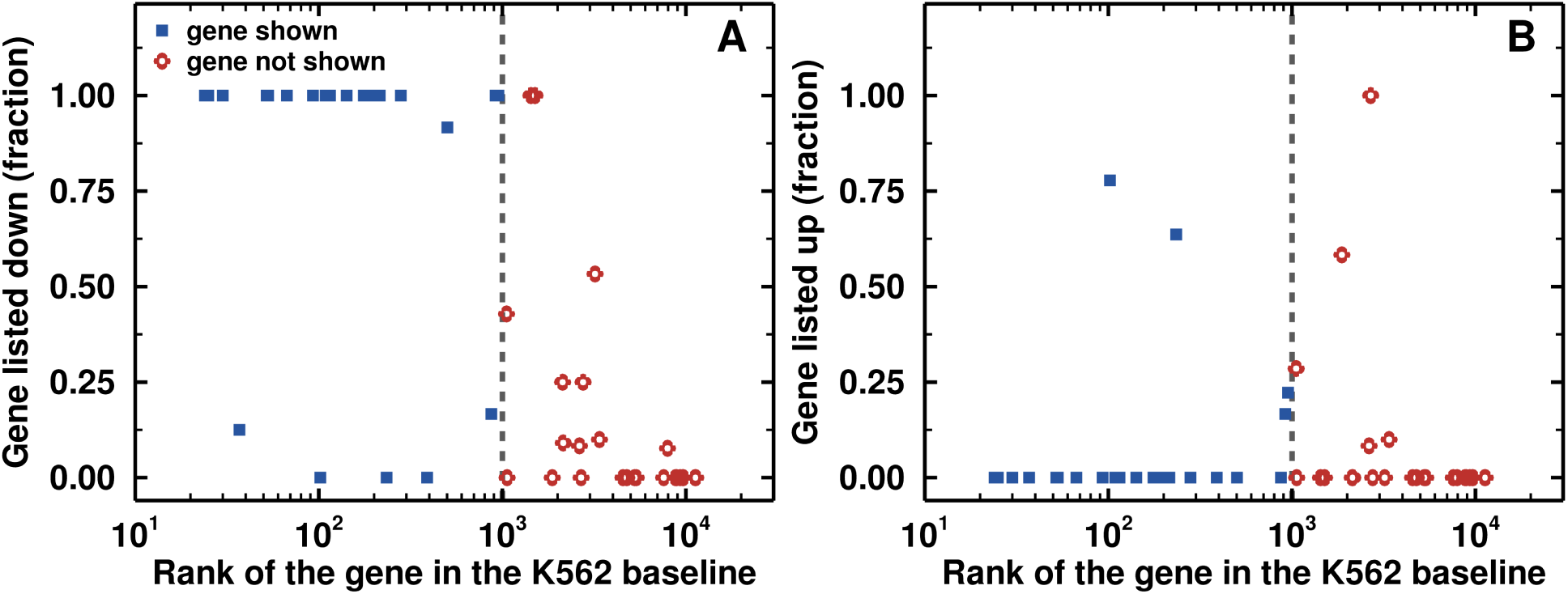
The knocked-down gene is lowered more often when the prompt shows it. One point is one knockdown on the K562 pseudobulk. **A**: the fraction of complete draws that list the knocked-down gene down, against the rank of the gene in the baseline. The prompt shows the first 1000 genes (dashed line). **B**: the fraction that list it up. *GBA1* is not on the K562 gene list and has no rank, so it is not drawn. Genes with no counts in the baseline have no rank either and are not drawn (Table 1), and *RPL5* has no complete draw and no fraction. Forty-seven of the 54 knockdowns are drawn.

**Table 1:** Knockdowns on the K562 pseudobulk, in two blocks of 27 ordered by rank. Rank is the place of the gene in the baseline, and the prompt shows the first 1000. Complete is the number of draws the model ended itself. Down and up are the complete draws that list the knocked-down gene in that direction. A gene with no counts in the 100 control cells has no rank. The *GBA1* row pools two runs of 16 and 32 draws.

| Gene | Rank | Shown | Complete | Down | Up | Gene | Rank | Shown | Complete | Down | Up |
|---|---|---|---|---|---|---|---|---|---|---|---|
| *RPL15* | 24 | yes | 11 of 16 | 11 | 0 | *HBD* | 1,870 | no | 12 of 16 | 0 | 7 |
| *RPS19* | 25 | yes | 4 of 16 | 4 | 0 | *UMPS* | 2,127 | no | 8 of 16 | 2 | 0 |
| *RPL11* | 30 | yes | 4 of 16 | 4 | 0 | *HBA1* | 2,145 | no | 11 of 16 | 1 | 0 |
| *RPS7* | 37 | yes | 8 of 16 | 1 | 0 | *SLC40A1* | 2,628 | no | 12 of 16 | 1 | 1 |
| *RPL5* | 45 | yes | 0 of 16 | 0 | 0 | *KLF1* | 2,682 | no | 6 of 16 | 0 | 6 |
| *RPS24* | 52 | yes | 4 of 16 | 4 | 0 | *ZBTB7A* | 2,749 | no | 4 of 16 | 1 | 0 |
| *RPL9* | 53 | yes | 3 of 16 | 3 | 0 | *PIEZO1* | 3,197 | no | 15 of 16 | 8 | 0 |
| *RPL17* | 67 | yes | 3 of 16 | 3 | 0 | *ANK1* | 3,379 | no | 10 of 16 | 1 | 1 |
| *RPL35A* | 93 | yes | 14 of 16 | 14 | 0 | *SEC23B* | 4,536 | no | 8 of 16 | 0 | 0 |
| *HBG2* | 102 | yes | 9 of 16 | 0 | 7 | *LARS2* | 4,758 | no | 7 of 16 | 0 | 0 |
| *RPS29* | 109 | yes | 16 of 16 | 16 | 0 | *SLC25A38* | 5,244 | no | 15 of 16 | 0 | 0 |
| *RPL27* | 115 | yes | 13 of 16 | 13 | 0 | *GCLC* | 5,357 | no | 10 of 16 | 0 | 0 |
| *RPS26* | 142 | yes | 16 of 16 | 16 | 0 | *SLC19A2* | 7,566 | no | 10 of 16 | 0 | 0 |
| *TPI1* | 176 | yes | 14 of 16 | 14 | 0 | *SPTB* | 7,933 | no | 13 of 16 | 1 | 0 |
| *RPS10* | 194 | yes | 16 of 16 | 16 | 0 | *SPTA1* | 8,765 | no | 4 of 16 | 0 | 0 |
| *HSPA9* | 215 | yes | 1 of 16 | 1 | 0 | *LIPA* | 8,894 | no | 9 of 16 | 0 | 0 |
| *HBG1* | 234 | yes | 11 of 16 | 0 | 7 | *TF* | 9,310 | no | 10 of 16 | 0 | 0 |
| *RPL31* | 280 | yes | 5 of 16 | 5 | 0 | *SIRPA* | 9,603 | no | 15 of 16 | 0 | 0 |
| *EPB41* | 389 | yes | 7 of 16 | 0 | 0 | *CYBB* | 9,659 | no | 10 of 16 | 0 | 0 |
| *MYC* | 502 | yes | 12 of 16 | 11 | 0 | *CUBN* | 11,219 | no | 8 of 16 | 0 | 0 |
| *GLRX5* | 871 | yes | 6 of 16 | 1 | 0 | *KCNN4* | 11,305 | no | 11 of 16 | 0 | 0 |
| *HK1* | 919 | yes | 12 of 16 | 12 | 2 | *ABCG5* | no counts | no | 15 of 16 | 0 | 4 |
| *SBDS* | 952 | yes | 9 of 16 | 9 | 2 | *BCL11A* | no counts | no | 3 of 16 | 0 | 0 |
| *CD47* | 1,053 | no | 7 of 16 | 3 | 2 | *EPB42* | no counts | no | 10 of 16 | 0 | 2 |
| *DHFR* | 1,061 | no | 12 of 16 | 0 | 0 | *HBB* | no counts | no | 11 of 16 | 0 | 1 |
| *GPI* | 1,431 | no | 7 of 16 | 7 | 0 | *SLC4A1* | no counts | no | 8 of 16 | 0 | 2 |
| *GATA1* | 1,506 | no | 2 of 16 | 2 | 0 | *GBA1* | not on the list | no | 32 of 48 | 0 | 0 |

The draws end equally often in the two groups: 198 of 368 are complete for the shown genes and 283 of 480 for the others (Fisher’s exact test, *p* = 0.14).

The knocked-down gene is lowered more often when the prompt shows it. Counted per knockdown, the gene is listed down in most complete draws for 17 of 23 shown genes and for 3 of 30 that are not shown. The fraction of complete draws that list it down separates the two groups (Mann–Whitney test over knockdowns, *p* = 2 × 10^−6^). Counted per draw the numbers are 158 of 198 against 27 of 283.

Neither group is uniform. Seventeen of the shown genes carry the result: *RPL15*, *RPS19*, *RPL11*, *RPS24*, *RPL9*, *RPL17*, *RPL35A*, *RPS29*, *RPL27*, *RPS26*, *TPI1*, *RPS10*, *HSPA9*, *RPL31*, *MYC*, *HK1* and *SBDS* are listed down in 156 of their 157 complete draws. Of the other six, *RPS7* and *GLRX5* are listed down once each, and *RPL5*, *HBG2*, *HBG1* and *EPB41* are listed down in none of their 27, *RPL5* having no complete draw at all. The two fetal haemoglobin genes are listed up instead: *HBG2* is listed up in 7 of 9 and *HBG1* is listed up in 7 of 11. A gene that the prompt does not show can still be lowered. *GPI*, *GATA1* and *PIEZO1* are listed down in 17 of their 24 complete draws, and seven more genes in at least one draw. Twenty of the thirty are never listed down. Two of them are listed up in most of their draws instead: *KLF1* is listed up in 6 of 6 and *HBD* is listed up in 7 of 12.

The result does not rest on the three knockdowns with the fewest complete draws (*RPL5* none, *HSPA9* one, *GATA1* two). Without them the gene is listed down in most complete draws for 16 of 21 shown genes and for 2 of 29 others (*p* = 1 × 10^−6^).

The cut at 1000 is not a sharp edge. The ten not-shown genes that are listed down at least once lie between rank 1053 and 7933. None of the twelve genes beyond rank 8000 or without counts is listed down in any draw. On the single shipped K562 cell of the first study *MYC* is at rank 1267 and is not shown, and it is still listed down in 13 of 14 complete draws.

By the rule fixed in advance (Section 2) the statement fails. On K562 the answer depends on whether the prompt shows the knocked-down gene.

### 3.3 A gene that the prompt shows is lowered under any knockdown

The read-out above counts a gene only under its own knockdown. The same gene is also recorded under every other knockdown of the same baseline, which gives the rate at which the model lowers it when nothing was done to it (Fig. 5).

**Figure 5:**
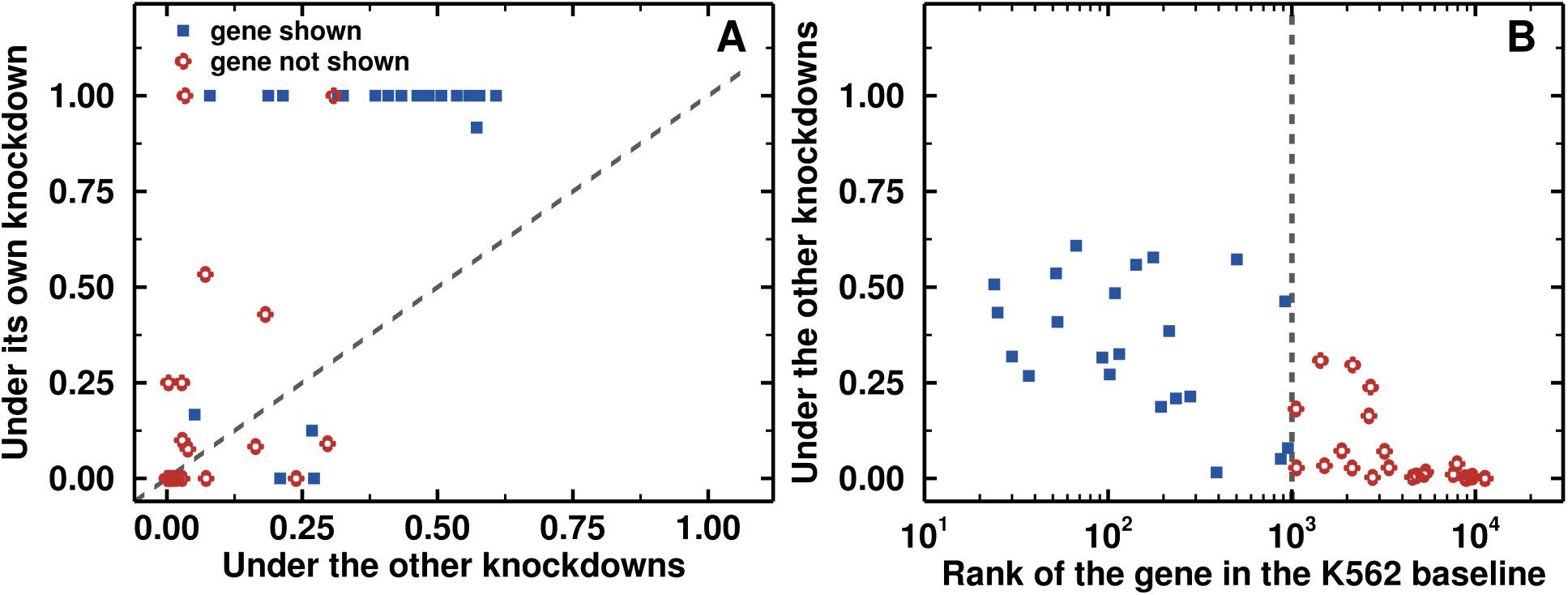
Most of the lowering is not the knockdown’s doing. One point is one knockdown on the K562 pseudobulk. The fraction is the share of complete draws that list the knocked-down gene down. **A**: under its own knockdown against under the other knockdowns that record the gene, of which there are 30 to 53, with equal rates as a dashed line. **B**: the rate under the other knockdowns against the rank of the gene in the baseline; the prompt shows the first 1000 genes (dashed line). *GBA1* is not on the K562 gene list and *RPL5* has no complete draw of its own, so neither is drawn, and the five genes with no counts in the baseline have no place on the rank axis of B.

A gene that the prompt shows is lowered under the other knockdowns as well. Over the 52 knockdowns with a rate of their own the mean fraction of complete draws that list the gene down is 0.35 for the shown genes and 0.05 for the others when its own knockdown is excluded (Mann–Whitney test over knockdowns, *p* = 7 × 10^−8^). *TPI1* is listed down in 216 of the 374 draws of other knockdowns and *KLF1*, which the prompt does not show, in 121 of 507. The difference between a gene’s own rate and its rate under the other knockdowns separates the two groups as well (mean 0.43 against 0.07, *p* = 0.001).

Fourteen of the 52 knockdowns lower their own gene in most of their complete draws and in at most half of the draws of the other knockdowns: *RPS19*, *RPL11*, *RPL9*, *RPL35A*, *RPS29*, *RPL27*, *RPS10*, *HSPA9*, *RPL31*, *HK1* and *SBDS*, which the prompt shows, and *GPI*, *GATA1* and *PIEZO1*, which it does not. So how highly the cell expresses a gene decides which genes an answer lowers at all, and the knockdown named in the question moves those lists little.

### 3.4 The name in the prompt is not what decides

A gene the prompt shows differs from a gene it does not in two ways at once. Its name stands in the prompt and the cell holds many counts of it. To take the two apart we asked twenty-one of the 22 knockdowns of the first two sets again with one edit to the prompt, described in Section 2. For the seven genes the prompt shows, the name was taken out of the lists. For the fourteen it does not show, the name was put in at place 1000. The expression values were left as they were and the question still named the gene.

Taking the name out does not stop the shown genes being lowered. They are listed down in 42 of 59 complete draws before the edit and in 38 of 55 after it (Fisher’s exact test, *p* = 0.84). Both times the same five of the seven are listed down in most draws. None of the seven is lowered less often after the edit (Fig. 6A).

**Figure 6:**
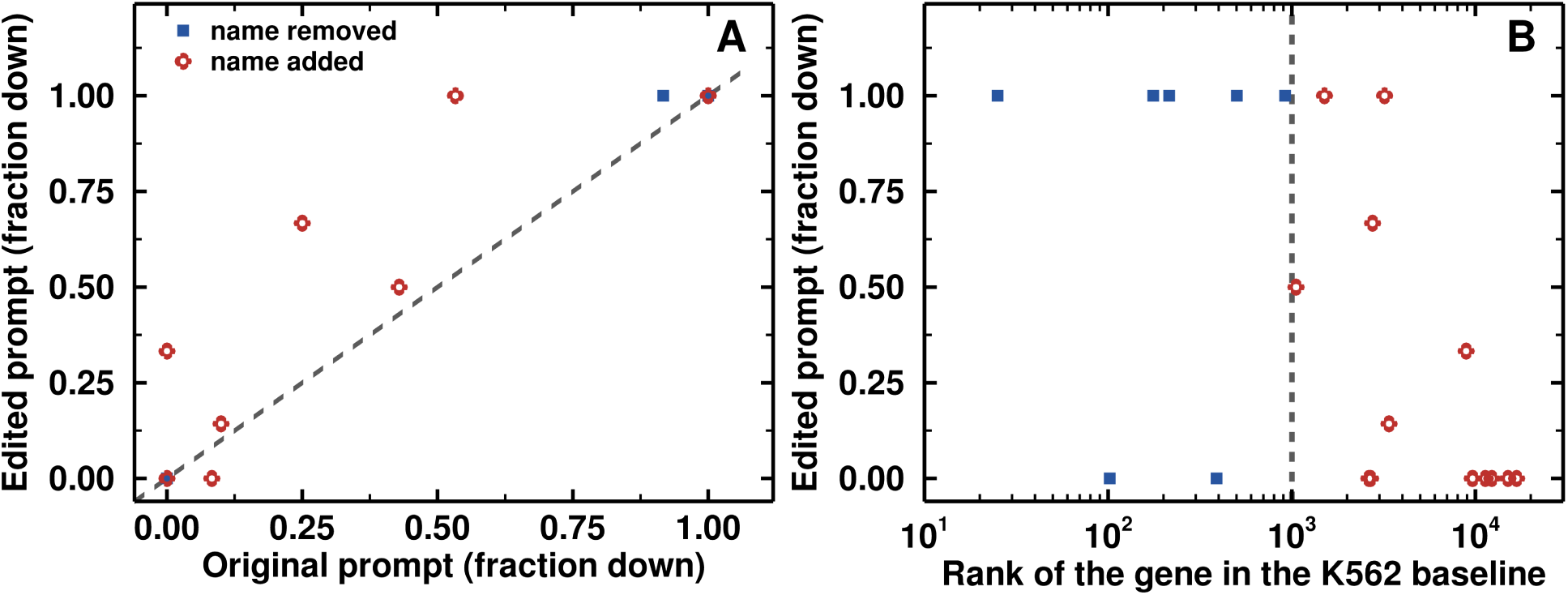
Taking the name out of the prompt does not stop the lowering. Twenty-one of the 22 knockdowns of the first two sets on the K562 pseudobulk asked twice, once with the baseline prompt and once with the name of the knocked-down gene edited in the gene lists of the prompt. Filled squares: the name was removed, for the seven genes the prompt shows. Open circles: the name was added at place 1000, for the fourteen it does not show. The fraction is the share of complete draws that list the knocked-down gene down. **A**: the edited prompt against the original one, with equal fractions as a dashed line. The 21 knockdowns fall on nine positions there, nine of them at the origin and five at (1, 1). **B**: the edited prompt against the rank of the gene in the baseline; the baseline prompt shows the first 1000 genes (dashed line).

Putting the name in does not lift the other fourteen to that level. They are listed down in 16 of 123 complete draws before the edit and in 23 of 111 after it (*p* = 0.12). Now three of the fourteen rather than two are listed down in most draws. Five genes rise and one falls. Two of the rises are *PIEZO1* from 8 of 15 to 10 of 10 and *LIPA* from none of 9 to 3 of 9. Of the seven genes beyond rank 8000, six stay at none.

So the name in the gene lists is not what sets the two groups apart. Expression is. The fraction follows the rank of the gene whether its name stands in the prompt or not (Fig. 6B).

### 3.5 Answers to different knockdowns share a core

Answers to different knockdowns share a core. We compared the first 100 genes listed down between pairs of complete draws on the K562 pseudobulk with the Jaccard index. Two draws of the same knockdown share 0.54 on average and two draws of different knockdowns 0.16 (2901 and 128427 pairs). For the genes listed up the values are 0.33 and 0.06. So an answer depends on the knockdown, but part of it does not. A core of genes is listed under almost every knockdown (Fig. 7). *PTMA* is among the first 100 genes listed down in 398 of 513 complete draws and under 49 of the 53 knockdowns with a complete draw, *HSPD1* in 372 and *NCL* in 370. The agreement between draws of the same knockdown separates shown from not-shown genes; the share of draws that end does not (Fig. 8). For the agreement the means over knockdowns are 0.63 and 0.44 (Mann–Whitney test, *p* = 1 × 10^−4^), with *GBA1* counted among the genes that are not shown, and for the share of draws that end 198 of 368 against 283 of 480 (Fisher’s exact test, *p* = 0.14), the counts of Section 3.2, which leave *GBA1* out. The overlap between answers to different knockdowns is the same in the two groups: the means over knockdowns are 0.16 and 0.16 for the genes listed down (*p* = 0.44) and 0.06 and 0.06 for those listed up (*p* = 0.58). The core the answers share does not depend on the prompt.

**Figure 7:**
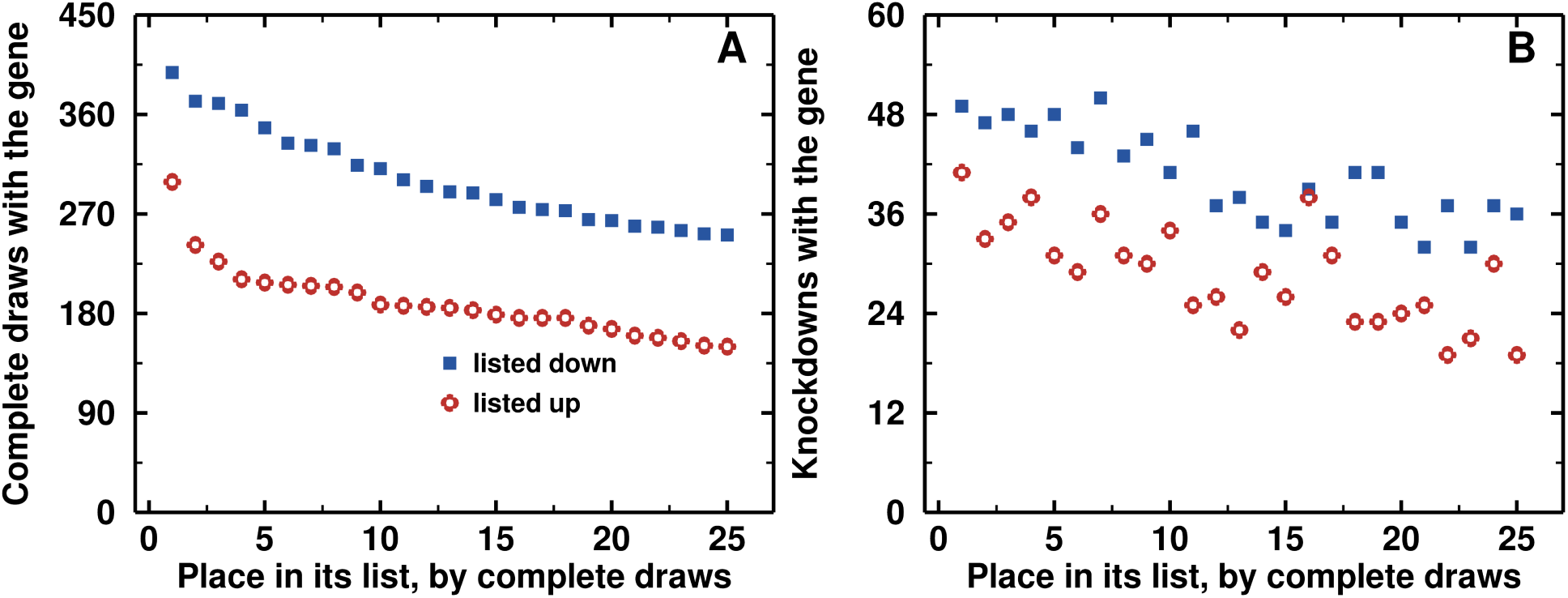
The core that answers share. The 25 most common genes of the list down and the 25 most common of the list up, on the K562 pseudobulk. The two series are different gene sets. Each is ordered by its own count of complete draws, so a place on the axis is a rank inside one list. **A**: the complete draws, of the 513 on that baseline, that have the gene among the first 100 listed down or up. **B**: the knockdowns, of the 53 with a complete draw, under which the gene appears at least once.

**Figure 8:**
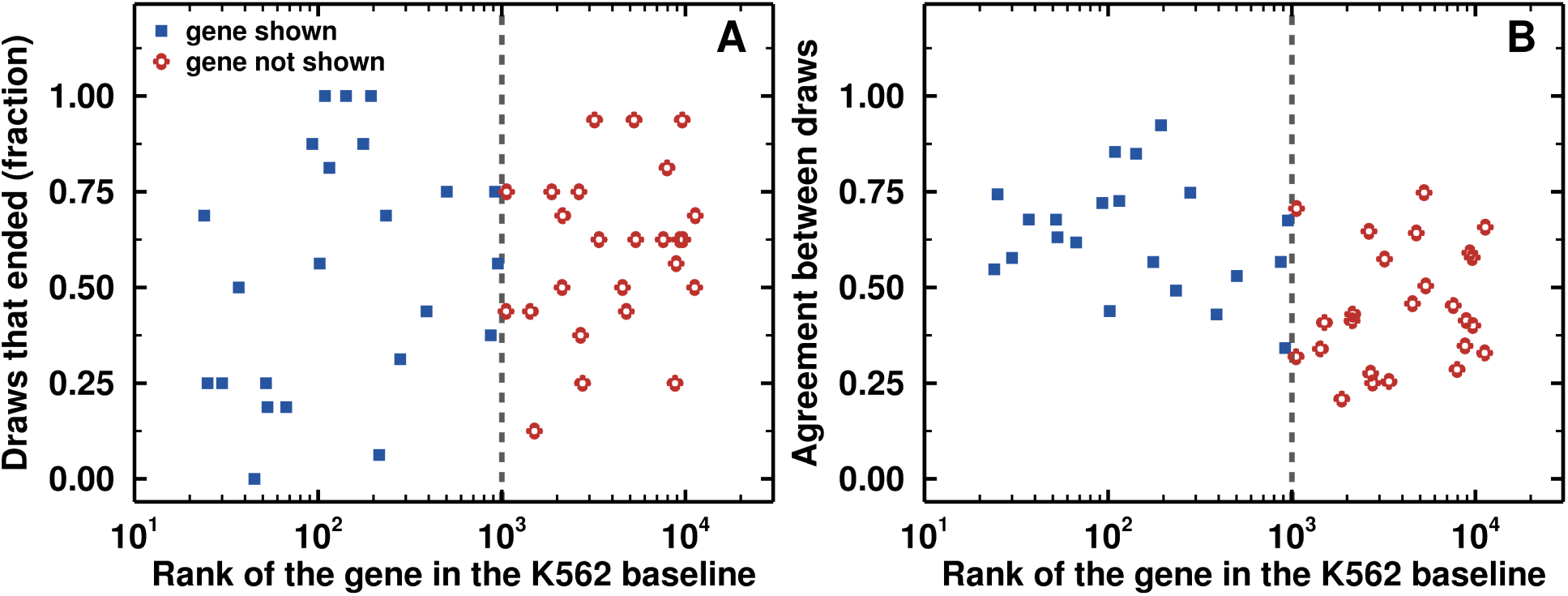
Completion and agreement between draws of one knockdown. One point is one knockdown on the K562 pseudobulk, filled where the prompt shows the knocked-down gene and open where it does not. The dashed line is the 1000 genes the prompt shows. **A**: the share of the 16 draws that ended by themselves. The five genes with no counts in the baseline, and *GBA1*, which is not on the K562 gene list, have no rank, so 48 of the 54 knockdowns are on the axis. **B**: the mean Jaccard index of the first 100 genes listed down between two complete draws of the same knockdown. Two knockdowns have no pair of complete draws, *RPL5* with none and *HSPA9* with one, so they are absent from B.

### 3.6 Gaucher disease as an example

Gaucher disease follows from the loss of *GBA1*. The gene is not on the K562 gene list. The model can be asked to knock it down, but the prompt cannot show it and no answer can list it. We asked the knockdown again with 32 draws, and 22 of them are complete.

As a reference we took 27 genes with a direction measured in macrophages or spleen of Gaucher patients against controls [56–60]. The measurements are of three kinds: microarray and RNA sequencing of patient-derived macrophages, transcript and protein in patient spleen, and enzyme activity in spleen homogenate. Each source, its cells and its evidence are in the public reference file. Twenty-two of the 27 are on the K562 gene list and the prompt shows two of them (*APOC1* and *APOE* ). The complete draws of the *GBA1* knockdown list 15 of the 22 at least once. For 11 of the 15 the measured direction is listed more often than the opposite one.

This agreement does not belong to *GBA1* (Fig. 9). The same 22 genes were recorded under the seven other knockdowns of the same run. There the measured direction is listed more often for 56 of the 78 pairs of gene and knockdown with a listing. The shares are 0.73 and 0.72. *PSAP* is measured up in Gaucher cells and is listed up in 21 of the 22 complete draws of the *GBA1* knockdown. It is also listed up in 37 of the 67 complete draws of the other seven. *APOE* is measured down and is listed up in 21 of 22. So a match with a disease signature has to be compared with the answers to other knockdowns before it is credited to the question.

**Figure 9:**
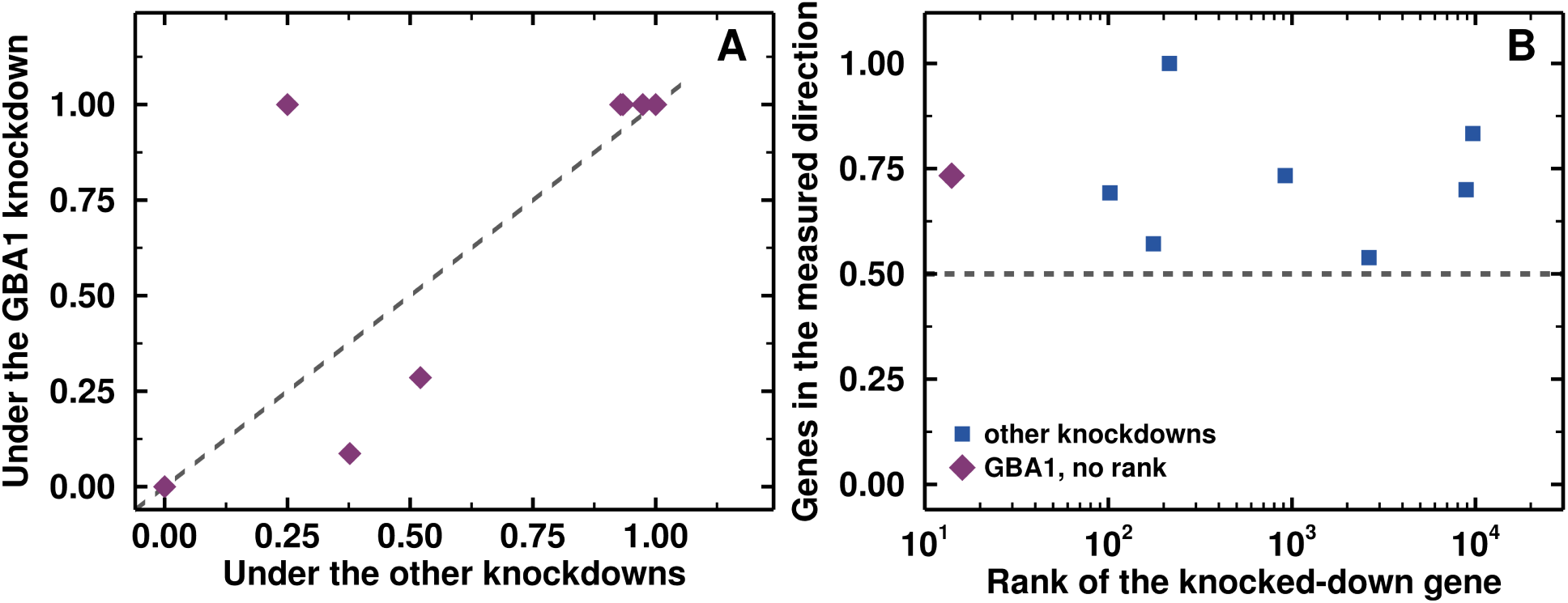
Agreement with the Gaucher reference is not special to *GBA1*. **A**: the share of a gene’s listings that are in the measured direction under the *GBA1* knockdown against the same share under the seven other knockdowns of that run. One point is one reference gene listed under *GBA1* and under at least one of the others, 15 of the 22 that are on the K562 gene list. Seven of the fifteen fall on (1, 1) and two on (0, 0), so eight points are visible. The dashed line is equal shares. **B**: per knockdown, the share of reference genes whose measured direction is listed more often than the opposite one, against the rank of the knocked-down gene. The dashed line is half the reference genes. *GBA1* is not on the K562 gene list and has no rank, so its point is drawn at the left.

### 3.7 On liver macrophages most answers do not end

Seven knockdowns were asked on the liver macrophage profile with 16 draws each. The prompt shows three of the genes (*LIPA*, *SLC40A1* and *CYBB* ) and does not show four (*GLA*, *GBA1*, *SMPD1* and *NPC1* ). Of the 112 draws, 18 ended. For the shown genes 3 of 48 draws ended and for the others 15 of 64. No knockdown has more than six complete draws and *GLA* has none. The other 94 draws ran to the token limit. The prompt takes 4249 to 4914 tokens and leaves 11,470 to 12,135 for the answer. On this baseline a draw that does not end lists 5835 genes on average. Of these 4079 are distinct and 1756 are repeats. Panel B of Fig. 10 pools the three baselines, where the means are 5719, 3734 and 1985. In the 18 complete draws the knocked-down gene is never listed down. It is listed up once (*CYBB* ).

**Figure 10:**
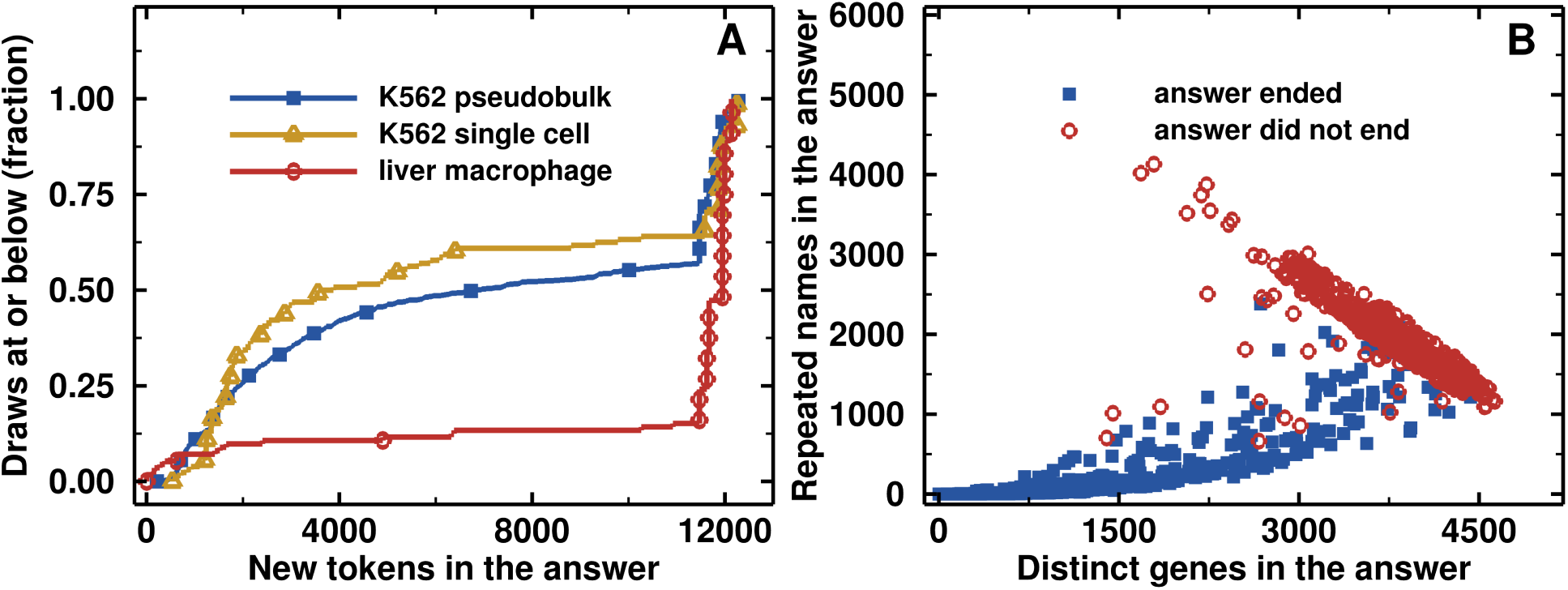
Answers that do not end. One point or step is one draw, 1136 in all. **A**: the share of draws that used at most that many new tokens. A draw that ends by itself stops at a median of 2158 tokens. A draw that does not end runs to the token budget its prompt leaves, 11,470 to 12,280 tokens. **B**: repeated gene names against distinct gene names in the same answer, pooled over the three baselines of A, which the legend names K562 pseudobulk, K562 single cell and liver macrophage. A draw that does not end begins to repeat names it has already listed.

### 3.8 What a question costs

The runs of this paper are 83 questions, 1344 draws and 23.3 GPU-hours. The model writes an answer one token at a time, so what a question costs is the number of tokens it decodes. Across the 83 questions the time is linear in the decode steps with *R*^2^ = 0.997 and a slope of 44.95 ms per step (Fig. 11A). Fitted on each question alone the rate has a median of 44.6 ms and a coefficient of variation of 1.2 per cent, over questions of 2.4 to 46.5 thousand steps. The rate belongs to the card. The length of the answer is the price.

**Figure 11:**
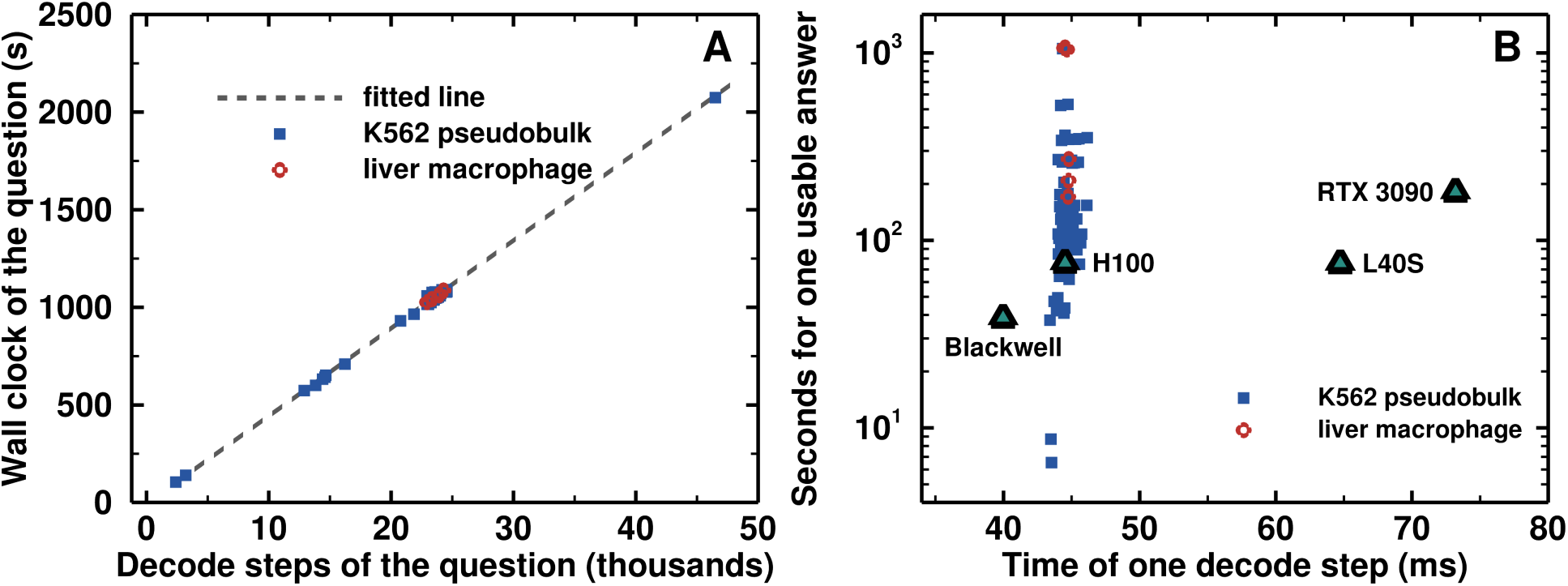
What a question costs. **A**: the time a question took against the decode steps it took, for all 83 questions of this paper on one H100. One point is one question and the colour is the baseline. The dashed line is the least squares fit, 44.95 ms per step with *R*^2^ = 0.997. **B**: the cost of one usable answer against the decoding rate, on a logarithmic scale. The questions decode at one rate and differ by more than a hundredfold in what a usable answer costs. Two questions returned no usable answer and are not on B. The triangles are the four GPUs of the first study on one common question [35], each placed at the rate measured on it.

Draws are decoded eight at a time, so a batch costs its longest draw. A draw that does not end runs to the token budget and holds its batch open to the end. Of the 168 batches here, 154 contain such a draw and ran to the budget the prompt leaves, 11,470 to 12,280 tokens, and the other 14 stopped at a median of 2962. The set therefore took 1.88 million decode steps where running every batch to the budget would take 1.98 million. A question of sixteen draws costs about eighteen minutes of one H100 whatever its answers do, and the measured mean is 1012 s. Of the 9.89 million tokens generated, 2.27 million stand in draws that ended and can be read.

One usable answer is what a question buys. The knockdown questions on the K562 baseline took 896 draws, 513 of them are usable, and one usable answer costs 106.6 s of H100 time. The division that runs through this paper costs nothing: 105.1 s per usable answer for the genes the prompt shows and 107.5 s for the genes it does not. The baseline is what shows up in the bill. On the liver macrophage profile 18 of 112 draws are usable, 84 per cent of the draws ran to the budget, and one usable answer costs 410.5 s, a factor of 3.9. A budget of 4000 tokens would cost a third as much per batch and give up the 28 per cent of complete draws that are longer than that.

A rate per decode step separates the GPU from the answer. The first study put one question to four cards and priced it per usable answer [35]. Per decode step those runs give 40.0 ms on an RTX PRO 6000 Blackwell, 44.5 ms on the H100, 64.7 ms on an L40S and 73.2 ms on a GeForce RTX 3090 (Fig. 11B; the 3090 decoded two draws at a time and the others eight). The H100 and the L40S cost nearly the same per usable answer there, and the L40S is 45 per cent slower per step. Both hold. The H100 run had an unfinished draw in each of its two batches and the L40S run in one of two, so the slower card decoded 17,423 steps against 23,800. The rate per step is the part that carries to the next question, and a pass costs that rate times the budget times the number of batches.

## 4 Discussion

Two things follow from these runs. The first is a property of the interface. The prompt shows 1000 genes, and 84 of the 135 diagnostic genes of three clinical panels are never among them in all seven baselines. This holds whatever the model has learned. Some genes are further away still. *GBA1* is not on the gene list of the K562 data, so on that cell the model can neither be shown the gene nor name it. Before a disease gene is asked about, its place in the baseline should be looked up.

The second is that the place matters. We wrote down beforehand that the answer would be called independent of the prompt if shown and not-shown genes did not separate on three read-outs. They separate on two. The model lists the knocked-down gene as lowered in most complete draws for 17 of 23 genes that the prompt shows and for 3 of 30 that it does not, and two draws of one knockdown agree more closely when the prompt shows the gene. The number of complete draws does not differ, and answers to different knockdowns overlap as much in one group as in the other. A knockdown lowers its own gene, so this is the read-out with a known answer. For most genes outside the prompt the model does not give it. Most of that lowering is not the knockdown’s doing. A gene the prompt shows is listed down under the other knockdowns at a rate of 0.35 and a gene it does not show at 0.05, and only fourteen of the 52 knockdowns lower their own gene in most of their complete draws while the others lower it in at most half of theirs. How highly the cell expresses a gene decides which genes an answer lowers, and the knockdown named in the question moves those lists little.

What separates the two groups is expression, not an edge at 1000. The 1000 genes of the prompt are the most expressed ones, so a gene that is shown is also a gene with many counts. The not-shown genes that are sometimes lowered all lie between rank 1053 and 7933, and *MYC* at rank 1267 of a single cell is lowered in 13 of 14 complete draws. The same gradient carries the lowering that has nothing to do with the question (Section 3.3): abundant genes are listed down whichever knockdown is asked. The name test keeps the cell and changes only whether the name stands in the prompt’s gene lists (Section 3.4). Taking the name out leaves the shown genes lowered as often. Putting it in does not raise the others to that level.

Part of every answer does not belong to the question. Two answers to different knockdowns share 0.16 of their first 100 lowered genes. The genes of the Gaucher reference are listed in the measured direction as often under seven other knockdowns as under *GBA1*. Agreement with a disease signature therefore needs control knockdowns beside it.

The genes of this knockdown set fall on either side of the prompt in a way that follows the biology of the cell line. The regulators that set the erythroid programme are all outside it. *GATA1* sits at rank 1506 [61], *KLF1* at 2682 [62] and *ZBTB7A* at 2749 [63], and *BCL11A* has no counts at all [64]. Disrupting the last of these is the mechanism of an approved gene therapy for sickle cell disease and *β*-thalassaemia [65]. The genes inside the prompt are the ribosomal proteins and the abundant enzymes and globins of the cell. A transcription factor does not need many transcripts to set a programme. The interface shows the cell by abundance, so the genes that run a lineage and carry many of its diseases are the ones it leaves out.

The cost of this protocol has the same simple form. A question of sixteen draws is two batches, a draw that does not end holds its batch to the token budget, and 154 of the 168 batches here contain such a draw. A question therefore costs the budget twice at 44.95 ms per decode step, about eighteen minutes of one H100, whatever the answers say (Section 3.8). What varies is how many draws can be read. That share is 0.57 on the K562 baseline and 0.16 on liver macrophages, so one usable answer costs 107 s on the one cell and 411 s on the other. The genes the prompt shows and the genes it does not cost the same.

Three directions follow. A larger set of knockdowns with measured responses would fix the size of the difference. Separating the genes by whether their knockdown is in the training data of the model would show whether the difference depends on it. The reference directions for Gaucher disease come from macrophages and spleen of patients, so a cell in which the storage diseases act is the natural next test.

## Data and code availability

The model is public (google/cellgemma-e4b). The gene panels are public at https://panelapp. genomicsengland.co.uk (panels 518, 1397 and 529). The single-cell data behind the macrophage profiles are public at CZ CELLxGENE (https://cellxgene.cziscience.com). The record of every draw is public at https://github.com/ZhaojieC/cellgemma-bench, in results/pass3, pass5, pass9, pass10 and pass11. Each record carries the generate time that Sec. 3.8 reads. The four-card timings are in results/gpu. The panel gene ranks, the reference list of the Gaucher panel and the scoring, specificity, name-test and cost scripts are in single_gene.

## References

[1] Charlotte Bunne, Yusuf Roohani, Yanay Rosen, Ankit Gupta, Xikun Zhang, Marcel Roed, Theo Alexandrov, Mohammed AlQuraishi, Patricia Brennan, Daniel B. Burkhardt, et al. How to build the virtual cell with artificial intelligence: priorities and opportunities. Cell, 187(25): 7045–7063, 2024. doi: 10.1016/j.cell.2024.11.015.

[2] Yusuf H. Roohani, Tony J. Hua, Po-Yuan Tung, Lexi R. Bounds, Feiqiao B. Yu, Alexander Dobin, Noam Teyssier, Abhinav Adduri, Alden Woodrow, Brian S. Plosky, Reshma Mehta, Benjamin Hsu, Jeremy Sullivan, Chiara Ricci-Tam, Nianzhen Li, Julia Kazaks, Luke A. Gilbert, Silvana Konermann, Patrick D. Hsu, Hani Goodarzi, and Dave P. Burke. Virtual Cell Challenge: toward a Turing test for the virtual cell. Cell, 188(13):3370–3374, 2025. doi: 10.1016/j.cell.2025.06.008.

[3] Abhinav K. Adduri, Dhruv Gautam, Beatrice Bevilacqua, Mohsen Naghipourfar, Alishba Imran, Rohan Shah, Noam Teyssier, Rishi Verma, Christopher Carpenter, Basak Eraslan, et al. Predicting cellular responses to perturbation across diverse contexts with State. Cell, 189(19): 5914–5931.e20, 2026. doi: 10.1016/j.cell.2026.07.052.

[4] Eric Wang, Parsa Mahmoudieh, Wei Zhou, Daniel Zhu, Samuel Alber, Michael Galkin, Lukas Fesser, Glenn Cameron, James M. George, Ahmad Humayun, Dave Steiner, Justin Chen, Aarush Sahni, Samuel I. Kim, Katharine Kelley, Vahab Mirrokni, Zoubin Ghahramani, Bryan Perozzi, Carl H. June, Zolt Arany, Pushmeet Kohli, Demis Hassabis, Raia Hadsell, Joelle Barral, Daniel J. Baker, and Shekoofeh Azizi. Predicting transcriptional responses to diverse perturbations with CellGemma. Technical report, Google DeepMind, 2026. 1 December 2026. Model: google/cellgemma-e4b.

[5] Atray Dixit, Oren Parnas, Biyu Li, Jenny Chen, Charles P. Fulco, Livnat Jerby-Arnon, Nemanja D. Marjanovic, Danielle Dionne, Tyler Burks, Raktima Raychowdhury, Britt Adamson, Thomas M. Norman, Eric S. Lander, Jonathan S. Weissman, Nir Friedman, and Aviv Regev. Perturb-seq: dissecting molecular circuits with scalable single-cell RNA profiling of pooled genetic screens. Cell, 167(7):1853–1866.e17, 2016. doi: 10.1016/j.cell.2016.11.038.

[6] Britt Adamson, Thomas M. Norman, Marco Jost, Min Y. Cho, James K. Nuñez, Yuwen Chen, Jacqueline E. Villalta, Luke A. Gilbert, Max A. Horlbeck, Marco Y. Hein, Ryan A. Pak, Andrew N. Gray, Carol A. Gross, Atray Dixit, Oren Parnas, Aviv Regev, and Jonathan S. Weissman. A multiplexed single-cell CRISPR screening platform enables systematic dissection of the unfolded protein response. Cell, 167(7):1867–1882.e21, 2016. doi: 10.1016/j.cell.2016.11. 048.

[7] Joseph M. Replogle, Reuben A. Saunders, Angela N. Pogson, Jeffrey A. Hussmann, Alexander Lenail, Alina Guna, Lauren Mascibroda, Eric J. Wagner, Karen Adelman, Gila Lithwick- Yanai, Nika Iremadze, Florian Oberstrass, Doron Lipson, Jessica L. Bonnar, Marco Jost, Thomas M. Norman, and Jonathan S. Weissman. Mapping information-rich genotype– phenotype landscapes with genome-scale Perturb-seq. Cell, 185(14):2559–2575.e28, 2022. doi: 10.1016/j.cell.2022.05.013.

[8] Thomas M. Norman, Max A. Horlbeck, Joseph M. Replogle, Alex Y. Ge, Albert Xu, Marco Jost, Luke A. Gilbert, and Jonathan S. Weissman. Exploring genetic interaction manifolds constructed from rich single-cell phenotypes. Science, 365(6455):786–793, 2019. doi: 10.1126/science.aax4438.

[9] Sanjay R. Srivatsan, José L. McFaline-Figueroa, Vijay Ramani, Lauren Saunders, Junyue Cao, Jonathan Packer, Hannah A. Pliner, Dana L. Jackson, Riza M. Daza, Lena Christiansen, Fan Zhang, Frank Steemers, Jay Shendure, and Cole Trapnell. Massively multiplex chemical transcriptomics at single-cell resolution. Science, 367(6473):45–51, 2020. doi: 10.1126/science.aax6234.

[10] Aravind Subramanian, Rajiv Narayan, Steven M. Corsello, David D. Peck, Ted E. Natoli, Xiaodong Lu, Joshua Gould, John F. Davis, Andrew A. Tubelli, Jacob K. Asiedu, et al. A next generation Connectivity Map: L1000 platform and the first 1,000,000 profiles. Cell, 171 (6):1437–1452.e17, 2017. doi: 10.1016/j.cell.2017.10.049.

[11] Stefan Peidli, Tessa D. Green, Ciyue Shen, Torsten Gross, Joseph Min, Samuele Garda, Bo Yuan, Linus J. Schumacher, Jake P. Taylor-King, Debora S. Marks, Augustin Luna, Nils Blüthgen, and Chris Sander. scPerturb: harmonized single-cell perturbation data. Nature Methods, 21(3):531–540, 2024. doi: 10.1038/s41592-023-02144-y.

[12] J. Zhang, A. A. Ubas, R. de Borja, V. Svensson, N. Thomas, N. Thakar, I. Lai, A. Winters, U. Khan, M. G. Jones, V. Tran, J. Pangallo, E. Papalexi, A. Sapre, H. Nguyen, O. Sanderson, M. Nigos, O. Kaplan, S. Schroeder, B. Hariadi, S. Marrujo, C. C. A. Salvino, G. Gallareta Olivares, R. Koehler, G. Geiss, A. Rosenberg, C. Roco, D. Merico, N. Alidoust, H. Goodarzi, and J. Yu. Tahoe-100M: A giga-scale single-cell perturbation atlas for context-dependent gene function and cellular modeling. bioRxiv, 2025. doi: 10.1101/2025.02.20.639398. Preprint, version 1, posted 2025-02-24; not peer reviewed.

[13] Mohammad Lotfollahi, F. Alexander Wolf, and Fabian J. Theis. scGen predicts single-cell perturbation responses. Nature Methods, 16(8):715–721, 2019. doi: 10.1038/s41592-019-0494-8.

[14] Mohammad Lotfollahi, Anna Klimovskaia Susmelj, Carlo De Donno, Leon Hetzel, Yuge Ji, Ignacio L. Ibarra, Sanjay R. Srivatsan, Mohsen Naghipourfar, Riza M. Daza, Beth Martin, Jay Shendure, Jose L. McFaline-Figueroa, Pierre Boyeau, F. Alexander Wolf, Nafissa Yakubova, Stephan Günnemann, Cole Trapnell, David Lopez-Paz, and Fabian J. Theis. Predicting cellular responses to complex perturbations in high-throughput screens. Molecular Systems Biology, 19 (6):e11517, 2023. doi: 10.15252/msb.202211517.

[15] Yusuf Roohani, Kexin Huang, and Jure Leskovec. Predicting transcriptional outcomes of novel multigene perturbations with GEARS. Nature Biotechnology, 42(6):927–935, 2024. doi: 10.1038/s41587-023-01905-6.

[16] Christina V. Theodoris, Ling Xiao, Anant Chopra, Mark D. Chaffin, Zeina R. Al Sayed, Matthew C. Hill, Helene Mantineo, Elizabeth M. Brydon, Zexian Zeng, X. Shirley Liu, and Patrick T. Ellinor. Transfer learning enables predictions in network biology. Nature, 618(7965): 616–624, 2023. doi: 10.1038/s41586-023-06139-9.

[17] Haotian Cui, Chloe Wang, Hassaan Maan, Kuan Pang, Fengning Luo, Nan Duan, and Bo Wang. scGPT: toward building a foundation model for single-cell multi-omics using generative AI. Nature Methods, 21(8):1470–1480, 2024. doi: 10.1038/s41592-024-02201-0.

[18] Minsheng Hao, Jing Gong, Xin Zeng, Chiming Liu, Yucheng Guo, Xingyi Cheng, Taifeng Wang, Jianzhu Ma, Xuegong Zhang, and Le Song. Large-scale foundation model on single-cell transcriptomics. Nature Methods, 21(8):1481–1491, 2024. doi: 10.1038/s41592-024-02305-7.

[19] Daniel Levine, Syed A. Rizvi, Sacha Lévy, Nazreen Pallikkavaliyaveetil, David Zhang, Xingyu Chen, Sina Ghadermarzi, Ruiming Wu, Zihe Zheng, Ivan Vrkic, Anna Zhong, Daphne Raskin, Insu Han, Antonio Henrique De Oliveira Fonseca, Josue Ortega Caro, Amin Karbasi, Rahul Madhav Dhodapkar, and David van Dijk. Cell2Sentence: teaching large language models the language of biology. In Proceedings of the 41st International Conference on Machine Learning, volume 235 of *PMLR*, pages 27299–27325, 2024.

[20] S. A. Rizvi, D. Levine, A. Patel, S. Zhang, E. Wang, S. He, D. Zhang, C. Tang, Z. Lyu, R. Darji, et al. Scaling large language models for next-generation single-cell analysis. bioRxiv, 2025. doi: 10.1101/2025.04.14.648850. bioRxiv 2025.04.14.648850.

[21] Zhaojie Chai, Nazanin Ahmadi Daryakenari, and George Em Karniadakis. A multiscale signaling–biophysical framework reveals mechanisms of macrophage-mediated RBC clearance in sickle cell and Gaucher disease. PNAS Nexus, 5(10):pgag348, 2026. doi: 10.1093/pnasnexuspgag348.

[22] Zhaojie Chai, Guansheng Li, Papa Alioune Ndour, Philippe Connes, Pierre A. Buffet, Melanie Franco, and George Em Karniadakis. In silico biophysics and rheology of blood and red blood cells in Gaucher disease. PLOS Computational Biology, 21(9):e1012705, 2025. doi: 10.1371/journal.pcbi.1012705.

[23] Zhaojie Chai, Jianlu Zheng, He Li, Ming Dao, and George Em Karniadakis. Quantifying reticulocyte biomechanics in health and disease. *arXiv preprint arXiv:2607.21810*, 2026.

[24] Zhaojie Chai, Jianlu Zheng, He Li, Ming Dao, and George Em Karniadakis. Quantifying the biophysical properties of stomatocytes in health and disease. Biophysical Journal, 125(23): 6578–6601, 2026. doi: 10.1016/j.bpj.2026.10.007.

[25] Zhaojie Chai, Jianlu Zheng, He Li, Ming Dao, and George Em Karniadakis. Splenic retention of echinocytes in stored blood and disease. *arXiv preprint arXiv:2611.16241*, 2026.

[26] Zhaojie Chai, Jianlu Zheng, He Li, Ming Dao, and George Em Karniadakis. The typical red cell makes too little vacuole material for coalescence to build the large vacuoles of pocked cells. *arXiv preprint arXiv:2610.22646*, 2026.

[27] Zhaojie Chai, Jianlu Zheng, He Li, Ming Dao, and George Em Karniadakis. Polymerization kinetics and the shape of sickled red cells. *arXiv preprint arXiv:2612.08288*, 2026.

[28] Zhaojie Chai, Marine de Person, Pierre A. Buffet, Mélanie Franco, and George Em Karniadakis. Quantifying the biophysical properties of red blood cells in Gaucher disease. Biophysical Journal, 125(23):6766–6785, 2026. doi: 10.1016/j.bpj.2026.10.021.

[29] Juan Diego Toscano, Zhaojie Chai, and George Em Karniadakis. GRAFT-ATHENA: Self-improving agentic teams for autonomous discovery and evolutionary numerical algorithms. *arXiv preprint arXiv:2605.11117*, 2026.

[30] Zhaojie Chai, Shiju Gu, and George Lykotrafitis. Dynamics of the axon plasma membrane skeleton. Soft Matter, 19(14):2514–2528, 2023. doi: 10.1039/d2sm01602h.

[31] Yihao Zhang, Zhaojie Chai, and George Lykotrafitis. Deep reinforcement learning with a particle dynamics environment applied to emergency evacuation of a room with obstacles. Physica A, 571:125845, 2021. doi: 10.1016/j.physa.2021.125845.

[32] Yihao Zhang, Zhaojie Chai, Yubing Sun, and George Lykotrafitis. A deep reinforcement learning model based on deterministic policy gradient for collective neural crest cell migration. *arXiv preprint arXiv:2007.03190*, 2020.

[33] Zhaojie Chai, Pierre A. Buffet, Mélanie Franco, and George Em Karniadakis. Receptor abundance alone underpredicts red blood cell adhesion in Gaucher disease. *arXiv preprint arXiv:2611.27960*, 2026.

[34] Zhaojie Chai, Anastasios V. Tzingounis, and George Lykotrafitis. The periodic axon membrane skeleton leads to Na nanodomains but does not impact action potentials. Biophysical Journal, 121(18):3334–3344, 2022. doi: 10.1016/j.bpj.2022.08.027.

[35] Zhaojie Chai and George Em Karniadakis. Auditing CellGemma: An independent evaluation of a cell-response language model. Manuscript in preparation, 2026. Code and stored answers: https://github.com/ZhaojieC/cellgemma-bench.

[36] alex00010. Measuring the setup, not the score: prompt format, rank-dominated magnitudes and evaluation-data ceilings in google/cellgemma-e4b. Zenodo, 2026. doi: 10.5281/zenodo.24943842. Preprint, version 1.

[37] Ashish Vaswani, Noam Shazeer, Niki Parmar, Jakob Uszkoreit, Llion Jones, Aidan N. Gomez, Lukasz Kaiser, and Illia Polosukhin. Attention is all you need. In *Advances in Neural Information Processing Systems (NeurIPS)*, volume 30, pages 5998–6008, 2017.

[38] Gemma Team, Thomas Mesnard, Cassidy Hardin, Robert Dadashi, Surya Bhupatiraju, Shreya Pathak, Laurent Sifre, Morgane Rivière, Mihir Sanjay Kale, Juliette Love, et al. Gemma: open models based on Gemini research and technology. *arXiv preprint arXiv:2403.08295*, 2024.

[39] Ari Holtzman, Jan Buys, Li Du, Maxwell Forbes, and Yejin Choi. The curious case of neural text degeneration. In International Conference on Learning Representations (ICLR), 2020. arXiv:1904.09751.

[40] Xuezhi Wang, Jason Wei, Dale Schuurmans, Quoc Le, Ed Chi, Sharan Narang, Aakanksha Chowdhery, and Denny Zhou. Self-consistency improves chain of thought reasoning in language models. In International Conference on Learning Representations (ICLR), 2023. arXiv:2203.11171.

[41] Constantin Ahlmann-Eltze, Wolfgang Huber, and Simon Anders. Deep-learning-based gene perturbation effect prediction does not yet outperform simple linear baselines. Nature Methods, 22(8):1657–1661, 2025. doi: 10.1038/s41592-025-02772-6.

[42] Gerold Csendes, Gema Sanz, Kristóf Z. Szalay, and Bence Szalai. Benchmarking foundation cell models for post-perturbation RNA-seq prediction. BMC Genomics, 26(1):393, 2025. doi: 10.1186/s12864-025-11600-2.

[43] Eric Kernfeld, Yunxiao Yang, Joshua S. Weinstock, Alexis Battle, and Patrick Cahan. A comparison of computational methods for expression forecasting. Genome Biology, 26(1):388, 2025. doi: 10.1186/s13059-025-03840-y.

[44] Ihab Bendidi, Shawn Whitfield, Kian Kenyon-Dean, Hanene Ben Yedder, Yassir El Mesbahi, Emmanuel Noutahi, and Alisandra K. Denton. Benchmarking transcriptomics foundation models for perturbation analysis: one PCA still rules them all. *arXiv preprint arXiv:2410.13956*, 2024.

[45] Ramon Viñas Torné, Maciej Wiatrak, Zoe Piran, Shuyang Fan, Liangze Jiang, Sarah A. Teichmann, Mor Nitzan, and Maria Brbić. Systema: a framework for evaluating genetic perturbation response prediction beyond systematic variation. Nature Biotechnology, 44(6):1050–1059, 2026. doi: 10.1038/s41587-025-02777-8.

[46] Kasia Z. Kedzierska, Lorin Crawford, Ava P. Amini, and Alex X. Lu. Zero-shot evaluation reveals limitations of single-cell foundation models. Genome Biology, 26(1):101, 2025. doi: 10.1186/s13059-025-03574-x.

[47] Yiqun Chen and James Zou. GenePT: a simple but effective foundation model for genes and cells built from ChatGPT. *bioRxiv*, 2024. doi: 10.1101/2023.10.16.562533. bioRxiv 2023.10.16.562533.

[48] Ian Walsh, Dmytro Fishman, Dario Garcia-Gasulla, Tiina Titma, Gianluca Pollastri, ELIXIR Machine Learning Focus Group, Jennifer Harrow, Fotis E. Psomopoulos, and Silvio C. E. Tosatto. DOME: recommendations for supervised machine learning validation in biology. Nature Methods, 18(10):1122–1127, 2021. doi: 10.1038/s41592-021-01205-4.

[49] Jack Gallifant, Majid Afshar, Saleem Ameen, Yindalon Aphinyanaphongs, Shan Chen, Giovanni Cacciamani, Dina Demner-Fushman, Dmitriy Dligach, Roxana Daneshjou, Chrystinne Fernandes, et al. The TRIPOD-LLM reporting guideline for studies using large language models. Nature Medicine, 31(1):60–69, 2025. doi: 10.1038/s41591-024-03425-5.

[50] Vijay Janapa Reddi, Christine Cheng, David Kanter, Peter Mattson, Guenther Schmuelling, Carole-Jean Wu, Brian Anderson, Maximilien Breughe, Mark Charlebois, William Chou, et al. MLPerf inference benchmark. In Proceedings of the ACM/IEEE 47th Annual International Symposium on Computer Architecture (ISCA), pages 446–459, 2020.

[51] Woosuk Kwon, Zhuohan Li, Siyuan Zhuang, Ying Sheng, Lianmin Zheng, Cody Hao Yu, Joseph E. Gonzalez, Hao Zhang, and Ion Stoica. Efficient memory management for large language model serving with PagedAttention. In Proceedings of the 29th ACM Symposium on Operating Systems Principles (SOSP), pages 611–626, 2023.

[52] Alexandra Sasha Luccioni, Yacine Jernite, and Emma Strubell. Power hungry processing: Watts driving the cost of AI deployment? In Proceedings of the 2024 ACM Conference on Fairness, Accountability, and Transparency (FAccT), pages 85–99, 2024.

[53] Antonio Rueda Martin, Eleanor Williams, Rebecca E. Foulger, Sarah Leigh, Louise C. Daugherty, Olivia Niblock, Ivone U. S. Leong, Katherine R. Smith, Oleg Gerasimenko, Eik Haraldsdottir, Ellen Thomas, Richard H. Scott, Emma Baple, Arianna Tucci, Helen Brittain, Anna de Burca, Kristina Ibañez, Dalia Kasperaviciute, Damian Smedley, Mark Caulfield, Augusto Rendon, and Ellen M. McDonagh. PanelApp crowdsources expert knowledge to establish consensus diagnostic gene panels. Nature Genetics, 51(11):1560–1565, 2019. doi: 10.1038/s41588-019-0528-2.

[54] Tallulah S. Andrews, Diana Nakib, Catia T. Perciani, Xue Zhong Ma, Lewis Liu, Erin Winter, Damra Camat, Sai W. Chung, Patricia Lumanto, Justin Manuel, Shantel Mangroo, Bettina Hansen, Bal Arpinder, Cornelia Thoeni, Blayne Sayed, Jordan Feld, Adam Gehring, Aliya Gulamhusein, Gideon M. Hirschfield, Amanda Ricciuto, Gary D. Bader, Ian D. McGilvray, and Sonya MacParland. Single-cell, single-nucleus, and spatial transcriptomics characterization of the immunological landscape in the healthy and PSC human liver. Journal of Hepatology, 80 (5):730–743, 2024. doi: 10.1016/j.jhep.2023.12.023.

[55] E. Madissoon, A. Wilbrey-Clark, R. J. Miragaia, K. Saeb-Parsy, K. T. Mahbubani, N. Georgakopoulos, P. Harding, K. Polanski, N. Huang, K. Nowicki-Osuch, R. C. Fitzgerald, K. W. Loudon, J. R. Ferdinand, M. R. Clatworthy, A. Tsingene, S. van Dongen, M. Dabrowska, M. Patel, M. J. T. Stubbington, S. A. Teichmann, O. Stegle, and K. B. Meyer. scRNA-seq assessment of the human lung, spleen, and esophagus tissue stability after cold preservation. Genome Biology, 21(1):1, 2019. doi: 10.1186/s13059-019-1906-x.

[56] Jacquelyn C. Serfecz, Afsoon Saadin, Clayton P. Santiago, Yuji Zhang, Søren M. Bentzen, Stefanie N. Vogel, and Ricardo A. Feldman. C5a activates a pro-inflammatory gene expression profile in human Gaucher iPSC-derived macrophages. International Journal of Molecular Sciences, 22(18):9912, 2021. doi: 10.3390/ijms22189912.

[57] Gertjan Kramer, Wouter Wegdam, Wilma Donker-Koopman, Roelof Ottenhoff, Paulo Gaspar, Marri Verhoek, Jessica Nelson, Tanit Gabriel, Wouter Kallemeijn, Rolf G. Boot, Jon D. Laman, Johannes P. C. Vissers, Timothy Cox, Elena Pavlova, Mary Teresa Moran, Johannes M. Aerts, and Marco van Eijk. Elevation of glycoprotein nonmetastatic melanoma protein B in type 1 Gaucher disease patients and mouse models. FEBS Open Bio, 6(9):902–913, 2016. doi: 10.1002/2211-5463.12078.

[58] Aslı İnci, Sümeyye Aydoğdu Demirel, Filiz Başak Cengiz Ergin, Gürsel Biberoğlu, İlyas Okur, Fatih Süheyl Ezgü, Leyla Tümer, Rıdvan Murat Öktem, and Serap Dökmeci. Transcriptomic profiling of monozygotic twins with type 1 Gaucher disease. Life, 16(5):741, 2026. doi: 10.3390/life16050741.

[59] Rolf G. Boot, Marri Verhoek, Maaike de Fost, Carla E. M. Hollak, Mario Maas, Boris Bleijlevens, Marielle J. van Breemen, Marjan van Meurs, Leonie A. Boven, Jon D. Laman, Mary Teresa Moran, Timothy M. Cox, and Johannes M. F. G. Aerts. Marked elevation of the chemokine CCL18/PARC in Gaucher disease: a novel surrogate marker for assessing therapeutic intervention. Blood, 103(1):33–39, 2004. doi: 10.1182/blood-2003-05-1612.

[60] C. E. Hollak, S. van Weely, M. H. van Oers, and J. M. Aerts. Marked elevation of plasma chitotriosidase activity. A novel hallmark of Gaucher disease. The Journal of Clinical Investigation, 93(3):1288–1292, 1994. doi: 10.1172/JCI117084.

[61] Yea Woon Kim, Seoyeon Kim, Chul Geun Kim, and AeRi Kim. The distinctive roles of erythroid specific activator GATA-1 and NF-E2 in transcription of the human fetal *γ*-globin genes. Nucleic Acids Research, 39(16):6944–6955, 2011. doi: 10.1093/nar/gkr253. PMID: 21609963.

[62] Dewang Zhou, Kaimao Liu, Chiao-Wang Sun, Kevin M. Pawlik, and Tim M. Townes. KLF1 regulates BCL11A expression and gamma- to beta-globin gene switching. Nature Genetics, 42 (9):742–744, 2010. doi: 10.1038/ng.637. PMID: 20676097.

[63] Takeshi Masuda, Xin Wang, Manami Maeda, Matthew C. Canver, Falak Sher, Alister P. W. Funnell, Chris Fisher, Maria Suciu, Gabriella E. Martyn, Laura J. Norton, Catherine Zhu, Ryo Kurita, Yukio Nakamura, Jian Xu, Douglas R. Higgs, Merlin Crossley, Daniel E. Bauer, Stuart H. Orkin, Peter V. Kharchenko, and Takahiro Maeda. Transcription factors LRF and BCL11A independently repress expression of fetal hemoglobin. Science, 351(6270):285–289, 2016. doi: 10.1126/science.aad3312. PMID: 26816381.

[64] Vijay G. Sankaran, Tobias F. Menne, Jian Xu, Thomas E. Akie, Guillaume Lettre, Ben Van Handel, Hanna K. A. Mikkola, Joel N. Hirschhorn, Alan B. Cantor, and Stuart H. Orkin. Human fetal hemoglobin expression is regulated by the developmental stage-specific repressor BCL11A. Science, 322(5909):1839–1842, 2008. doi: 10.1126/science.1165409. PMID: 19056937.

[65] Haydar Frangoul, David Altshuler, M. Domenica Cappellini, Yi-Shan Chen, Jennifer Domm, Brenda K. Eustace, Juergen Foell, Josu de la Fuente, Stephan Grupp, Rupert Handgretinger, Tony W. Ho, Antonis Kattamis, Andrew Kernytsky, Julie Lekstrom-Himes, Amanda M. Li, Franco Locatelli, Markus Y. Mapara, Mariane de Montalembert, Damiano Rondelli, Akshay Sharma, Sujit Sheth, Sandeep Soni, Martin H. Steinberg, Donna Wall, Angela Yen, and Selim Corbacioglu. CRISPR-Cas9 gene editing for sickle cell disease and *β*-thalassemia. New England Journal of Medicine, 384(3):252–260, 2021. doi: 10.1056/NEJMoa2031054. PMID: 33283989.

